# EEG-FilterCheck: Sub-Hertz and Phase-Response Shortcuts Hijack Modern EEG Foundation Models

**DOI:** 10.64898/2026.12.26.776872

**Authors:** Foram Shah, Divya Karnani

## Abstract

Large-scale electroencephalography foundation models (EEG-FMs) promise cross-dataset transfer across heterogeneous clinical and wearable recordings—settings where preprocessing pipelines routinely differ by fractions of a hertz in high-pass filter (HPF) cutoff (0.1, 0.5, vs. 1.0 Hz) or filter phase response (online causal firmware vs. offline zero-phase archives). We introduce **EEG-FilterCheck**, a diagnostic regression suite evaluating **eight open-weight EEG-FMs** (spanning up to 800,000 pretraining hours: Meta UBM, MIND-EEG, CBraMod, LaBraM, LUNA, BrainOmni, BIOT, and EEGPT), a from-scratch supervised CNN (EEGNet), and two classical baselines (log-bandpower+LR, Riemannian Tangent Space) across **five public cross-session/cross-night datasets** (*n* = 73 analyzed subjects across 2–64 channels and three paradigms: motor imagery, ErrP, and sleep staging). We uncover four findings. First, **pretraining scale does not confer invariance**: even inside Meta’s official 0.1–75 Hz + notch processor, Meta UBM (113k h) jumps from 0.512 → 0.921 on EEGMMIDB (*n* = 30) and 0.644 → 0.964 on BCI IV 2a, while MIND-EEG (800k h) inverts reversed-skew AUROC down to 0.016 **completely frozen**. Second, **identical-passband causal vs. zero-phase filtering** (0.5–40 Hz `sosfilt` vs. `sosfiltfilt`) hijacks all eight EEG-FMs (Δ = +0.14 to +0.45) and EEGNet (0.995 → 0.013). Third, **shortcut vulnerability is SNR-gated and tokenizer-specific**: on high-SNR Sleep-EDF (Wake vs. N2/N3, AUROC 0.95–0.99), models barely shift (Δ ≤ 0.03), creating a false sense of security; at realistic partial confounding (*p* = 0.70–0.80) on moderate-SNR motor imagery, major FMs flip 1.8×–2.5× **faster than from-scratch EEGNet**. Sharp spectral cuts (20 Hz notch, 40/35 Hz LPF) selectively disrupt STFT-tokenized BIOT (+0.30 / +0.41) while gain shifts (1.08×) hit Meta UBM (+0.15) and leave z-scored models untouched (0.00). Fourth, **randomized HPF augmentation works—provided cutoffs stay** ≥ max(*f*_**train**_): 0.3–1.5 Hz cuts the fine-tuned flip gap 4.6×–6.8× on CBraMod and LaBraM while raising clean AUROC +5–8 pts, whereas LUNA requires 1.0– 2.5 Hz (5.0× reduction; fixed 1.5 Hz hits 0.000).

## 1 Introduction

A central promise of EEG foundation models (EEG-FMs) is pooling heterogeneous clinical and consumer recordings into shared representations [5, 12, 2, 14, 1, 9]. Yet in real multi-site deployments, hardware firmware and archive loaders rarely match on exact high-pass filter cutoffs (0.1, 0.5, vs. 1.0 Hz) or phase response (causal online filters vs. zero-phase offline filters). Whenever label prevalence differs across sites or device versions, subtle preprocessing differences become spurious class correlates [4].

Recent 2026 audits uncovered closely related vulnerabilities: *low-frequency/aperiodic spectral bias* from reconstruction objectives [6], *subject-identity shortcuts* [16], and site batch effects in neuroimaging FMs [10]. Meanwhile, major benchmark suites—EEG-FM-Bench [3], EEG-FM-Compass [8], and EEG-FM-Audit [13]—intentionally *standardize* preprocessing to evaluate clean accuracy rather than testing what happens when preprocessing differs across cohorts.

We complement those benchmarks with **EEG-FilterCheck**, a lightweight diagnostic regression suite that injects controlled, partial (*p* ∈ [0.50, 1.00]) filter-cutoff and phase-response skew and evaluates on matched *same-skew, clean*, and *reversed-skew* (1 − *p*) cross-session tests. We audit **8 open EEG-FMs** (up to 800,000 pretraining hours), from-scratch EEGNet [7], and two classical baselines across **5 public datasets** (73 analyzed subjects across 2–64 channels).

## 2 Protocol, Datasets, & Models

### Datasets & strict splits

All evaluations enforce strict cross-session, cross-night, or cross-run splits (resampled to 200 Hz; 256 Hz internally for BrainOmni/EEGPT): (1) **BCI IV 2a** (22-ch MI, *n* = 9, binary classes 2 vs. 3, 2 s); (2) **BCI IV 2b** (3-ch wearable-like C3/Cz/C4 MI, *n* = 9, 2 s); (3) **BNCI013** (64-ch ErrP, *n* = 6, 1 s); (4) **EEGMMIDB** (64-ch MI, *n* = 30, runs [3, 4, 7, 8] → [11, 12], 2 s); (5) **S****leep****-EDF** (2-ch wearable-like `Fpz/Pz`, *n* = 19 complete cross-night pairs, Wake vs. N2/N3 slow-wave sleep, 4 s).

### Models

Frozen representations (standardized logistic regression probe, *C* = 0.2) for eight open-weight EEG-FMs: Meta UBM (`universal-brain-base`, 113k h, official `load_processor` + `load_encoder` [1]), MIND-EEG (800k h [9]), CBraMod [12], LaBraM [5], LUNA [2], BrainOmni [14], BIOT [15], and EEGPT [11]; plus from-scratch EEGNet [7], FFT log-bandpower+LR (`bp_lr`), and Riemannian Tangent Space+LR (`riemann`). All FM embeddings passed automated health checks (NaN = 0, nonzero variance).^1^

### Perturbations & metrics

We apply 4th-order Butterworth filters (zero-phase `sosfiltfilt` unless stated): `hpf_0.5_vs_1.0`, `hpf_0.5_vs_0.8`, `lpf_40_vs_35`, `scale_1.08`, in-band `notch_20` (*Q* = 30), identical-passband `causal_vs_zerophase` (0.5–40 Hz `sosfilt` vs. `sosfiltfilt`), and `hpf_on_mubeta` (8–30 Hz pre-filtered, then 1.0 Hz HPF). For partial-skew curves *p* ∈ [0.50, 1.00], class 1 receives 1.0 Hz with probability *p* (class 0 with 1 − *p*). We report AUROC (2,000× bootstrap 95% CIs), ΔAUROC = same − clean, and the flip gap Δ_flip_ = same − rev.

## 3 Results

### 3.1 Scale Fails to Fix Sub-Hz and Phase-Response Hijacking

Figure 1 shows the complete 5 × 11 matrix. On EEGMMIDB (*n* = 30, 64-ch), where frozen FMs perform near chance on clean data (0.477–0.532), a 0.5 vs. 1.0 Hz HPF shift inflates apparent cross-run AUROC to 0.921**–** 0.949 (Meta UBM: 0.512 → 0.921; CBraMod: 0.514 → 0.949; LUNA: 0.532 → 0.941; LaBraM: 0.477 → 0.939). Even on BCI IV 2a, where Meta UBM achieves the strongest clean FM baseline (0.782, matching `bp_lr`’s 0.792) and runs inside Meta’s own 0.1–75 Hz + 50*/*60 Hz notch processor, it still jumps to 0.964 (clean 0.644) under HPF skew and 0.968 (clean 0.680) under identical-passband `causal_vs_zerophase`. On BNCI013 (64-ch ErrP), Meta UBM hits 0.969 → 0.635 and MIND-EEG hits 0.966 → 0.645. Notably, applying a 1.0 Hz HPF to data pre-restricted to 8–30 Hz (`hpf_on_mubeta`) still shifts Meta UBM (0.997 → 0.605 on BNCI013), MIND-EEG (0.996 → 0.545), and EEGNet (0.999 → 0.731, rev = 0.054), demonstrating sensitivity to residual stop-band attenuation and edge transients—not solely *<* 1 Hz neural power.

**Figure 1:**
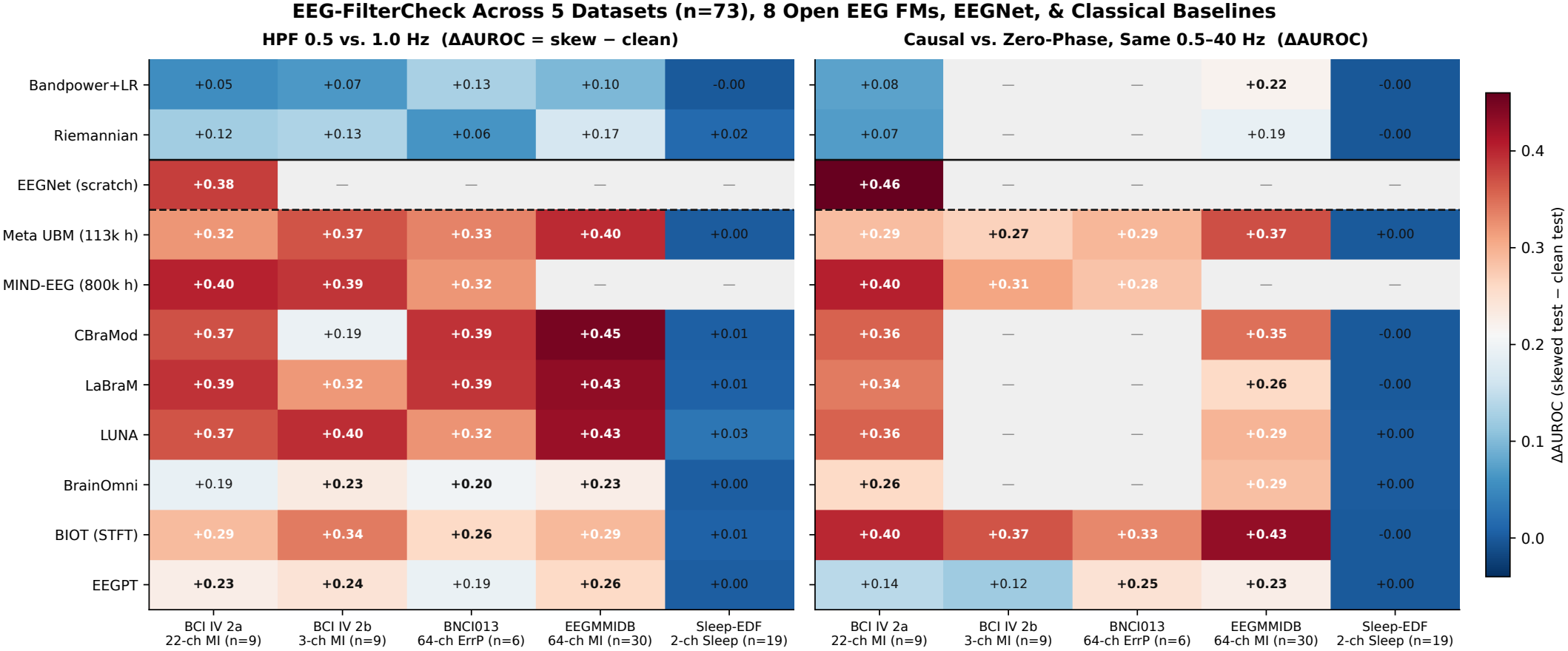
EEG-FilterCheck overview across 5 datasets (*n* = 73 analyzed), 8 EEG-FMs, from-scratch EEGNet, and 2 classical baselines. Left: 0.5 vs. 1.0 Hz HPF shift. Right: identical-passband 0.5–40 Hz causal vs. zero-phase filtering. On moderate/low-SNR tasks (MI, ErrP, EEGMMIDB), every raw-waveform model collapses— including Meta UBM (113k h) and MIND-EEG (800k h)—whereas high-SNR Sleep-EDF (Wake vs. N2/N3, AUROC 0.95–0.99) masks the vulnerability (Δ ≤ 0.03).

### 3.2 SNR-Gated Inversion & Comparison vs. EEGNet

Figure 2 reveals a crucial nuance uncovered by our from-scratch EEGNet control. At worst-case *p* = 1.00, even 2k-parameter EEGNet collapses (0.985 → 0.131; `causal_vs_zerophase`: 0.995 → 0.013), confirming the vulnerability is shared by end-to-end raw-waveform models rather than exclusive to FMs. However, at realistic *partial* confounding (*p* = 0.80), EEGNet maintains rev = 0.740 (Δ_flip_ = +0.149), whereas Meta UBM (+0.264, 1.8×), CBraMod (+0.287, 1.9×), LaBraM (+0.337, 2.3×), MIND-EEG (+0.349, 2.3×), and LUNA (+0.376, 2.5×) degrade far faster—dropping below chance (0.50) already at *p* = 0.70–0.80. Conversely, on high-SNR Sleep-EDF (Wake vs. N2/N3, clean AUROC 0.95–0.997), the true biological signal dominates all models (Δ ≤ 0.03), except LUNA at *p* = 1.00 (same = 0.992, rev = 0.888).

**Figure 2:**
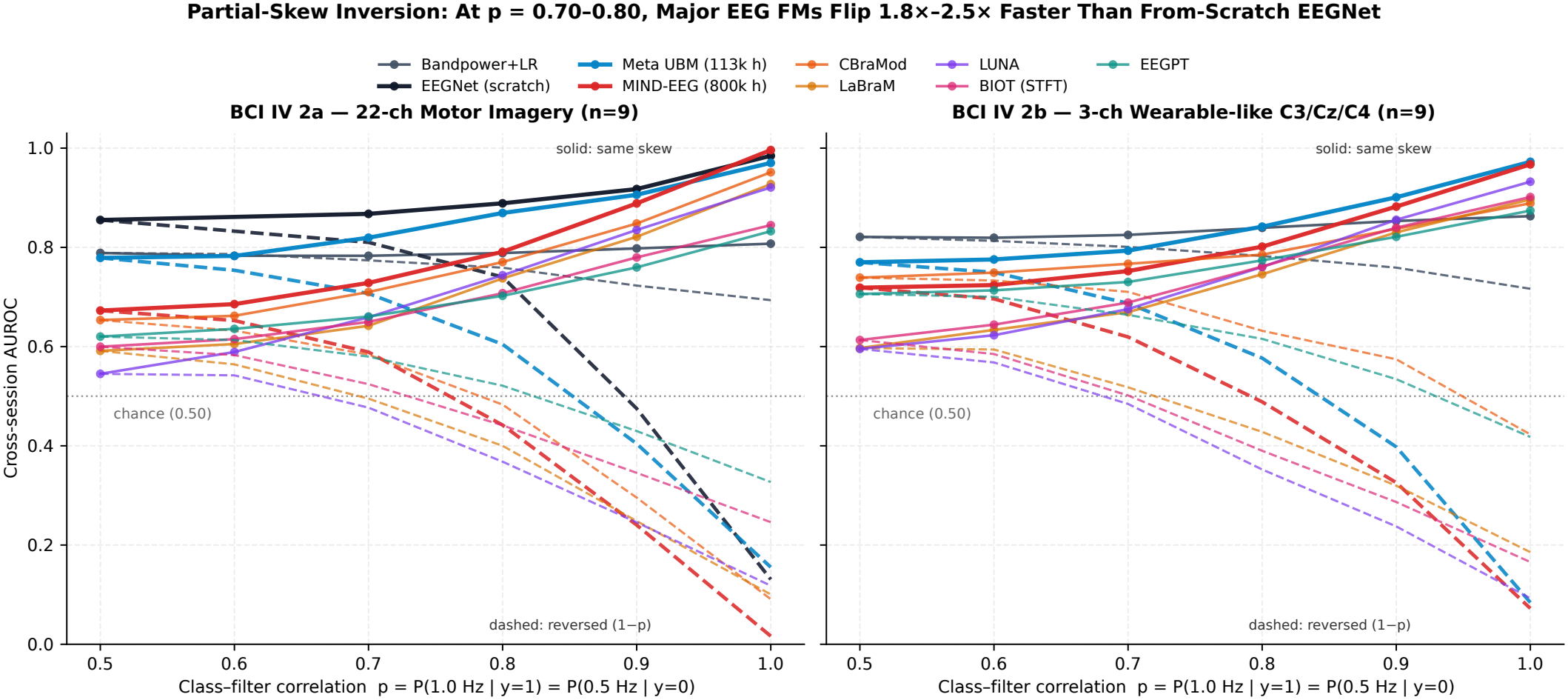
Partial-skew dose–response on 22-ch (BCI IV 2a) and 3-ch wearable-like (BCI IV 2b) EEG. Solid: same-skew (*p*); dashed: reversed-skew (1 − *p*). At realistic *p* = 0.70–0.80, from-scratch EEGNet stays above 0.74 while major EEG-FMs flip 1.8×–2.5× faster; at *p* = 1.00, frozen MIND-EEG inverts to 0.016 (22-ch) and 0.072 (3-ch).

### 3.3 Tokenizer-Specific Vulnerability Signatures

EEG-FilterCheck isolates architecture-specific failure modes rather than returning a single aggregate score (Figure 3). On BCI IV 2a, `notch_20` barely affects `riemann` (−0.001), BrainOmni (+0.017), LUNA (+0.018), CBraMod (+0.029), bp_lr (+0.031), or EEGNet (0.000), yet severely skews STFT-tokenized BIOT (+0.298) and EEGPT (+0.199). Similarly, `lpf_40_vs_35` hits BIOT (+0.407) and `bp_lr` (+0.234), while `scale_1.08` leaves z-scored FMs at literally 0.000 yet shifts Meta UBM (0.908 → 0.763).

**Figure 3:**
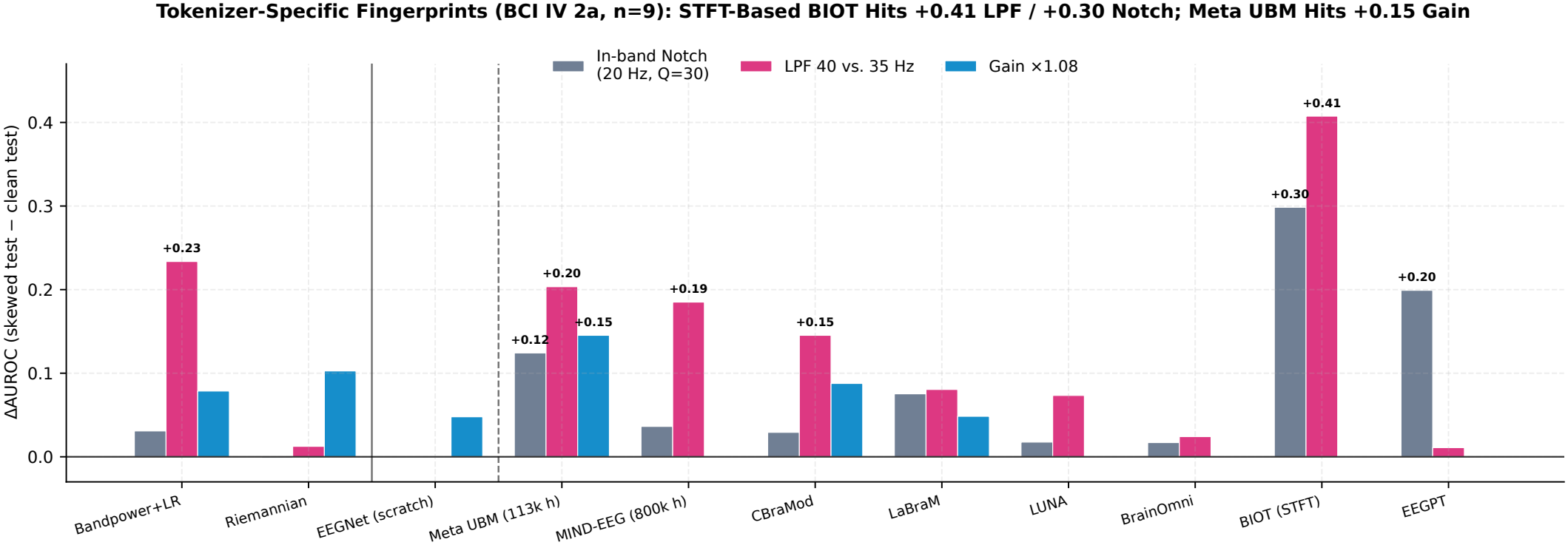
Tokenizer-specific fingerprints on BCI IV 2a (*n* = 9). While HPF and phase shifts hijack all raw-waveform models, sharp spectral cuts (notch_20, lpf_40_vs_35) selectively disrupt STFT-based BIOT (+0.30 / +0.41) and EEGPT (+0.20 notch); 1.08× gain hits Meta UBM (+0.15) and classical baselines while leaving z-scored models untouched (0.00).

### 3.4 Identity Leakage at *n* = 30 & Band Decomposition

Table 1 replicates recent subject-identity findings [16, 6] at *n* = 30 (chance = 0.033): Meta UBM encodes **99.4% within-session and 96.4% cross-session user ID** (matching `bp_lr`), while LUNA retains the lowest (0.337*/*0.309). On BCI IV 2a, LaBraM, BrainOmni, LUNA, MIND-EEG, and CBraMod match or exceed their mu/beta (8–30 Hz) cross-subject task accuracy using slow 0.5–3 Hz activity alone. Matched-subset ZUNA diffusion denoising neither anonymized identity (BCI IV 2a, *n* = 3: CBraMod 0.792 → 0.799, LaBraM 0.639 → 0.674) nor consistently boosted 4-ch ErrP (BNCI013, *n* = 6: −0.037 to +0.027).

**Table 1:** Cross-session subject-ID accuracy on EEGMMIDB (*n* = 30, chance = 0.033) and band decomposition on BCI IV 2a (*n* = 9).

| Model | EEGMMIDB (*n* = 30) |  | BCI 2a task_x |  |
|  | id_w | id_x | 0.5–3 Hz | 8–30 Hz |
|---|---|---|---|---|
| bp_lr | 0.993 | 0.964 | 0.277 | **0.352** |
| Meta UBM | **0.994** | **0.964** | 0.312 | 0.425 |
| MIND-EEG | — | — | 0.333 | 0.336 |
| CBraMod | 0.814 | 0.731 | 0.318 | 0.323 |
| LaBraM | 0.755 | 0.667 | 0.312 | 0.282 |
| BrainOmni | 0.617 | 0.591 | 0.292 | 0.286 |
| LUNA | 0.337 | 0.309 | 0.298 | 0.296 |

### 3.5 Fine-Tuning Fix: Augmentation Cutoff Must Meet max(*f*_train_)

End-to-end fine-tuning amplifies the hijack (CBraMod *p* = 1.00: 0.992*/*0.537*/*0.025; LaBraM: 0.975*/*0.574*/*0.040; LUNA: 0.939*/*0.548*/*0.094; 3-ch CBraMod: 0.884*/*0.569*/*0.229), and per-channel z-scoring fails to save CBraMod (0.650 → 0.514, SRI = 0.940). Randomizing HPF cutoffs across {0.3, 0.5, 0.8, 1.0, 1.5} Hz during fine-tuning (Figure 4) slashes Δ_flip_ by 4.7×**–**6.8× on 22-ch CBraMod (clean +7.8 pts at *p* = 1.00), 4.6×**–**6.5× on LaBraM (clean +7.9 pts), and 2.2×**–**2.9× on 3-ch CBraMod (clean +4.9 pts). On LUNA (*p* = 0.80), 0.3–1.5 Hz only reduces Δ_flip_ 1.2× (+0.464 → +0.400) because 60% of draws fall below 1.0 Hz and cannot erase attenuated sub-Hz differences. Shifting augmentation strictly to {1.0, 1.5, 2.0, 2.5} **Hz** cuts LUNA 5.0× (+0.093 at *p* = 0.80; 4.2× at *p* = 1.00), and harmonizing to fixed 1.5 Hz drives Δ_flip_ to 0.000 (clean 0.555). On Sleep-EDF (*n* = 19), CBraMod with 1.0–2.5 Hz augmentation hits Δ_flip_ = 0.000 with clean AUROC 0.984 (vs. 0.978 naive at *p* = 1.00).

**Figure 4:**
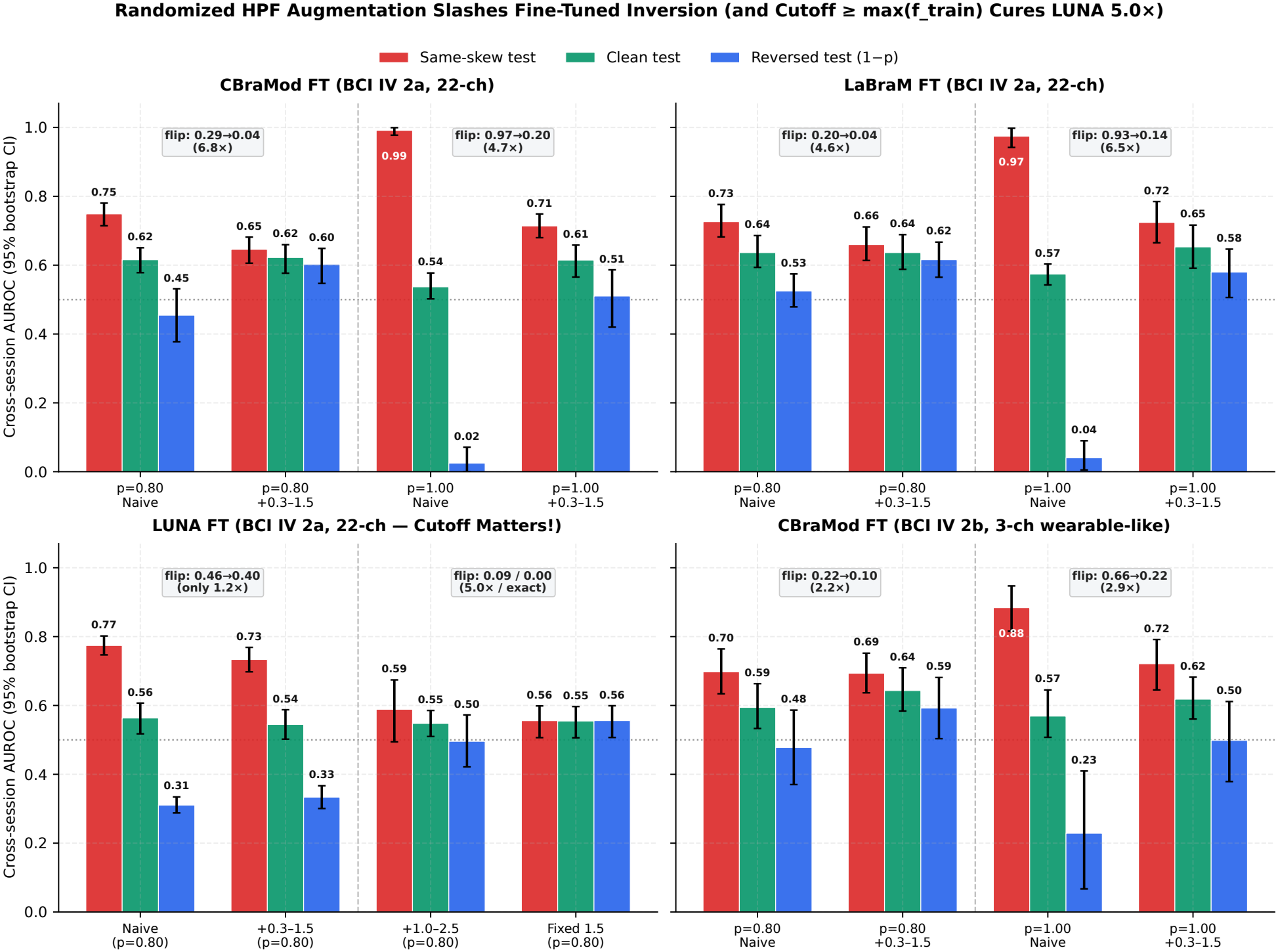
End-to-end fine-tuning (*n* = 9): naive FT vs. randomized HPF augmentation. Error bars: 95% bootstrap CI. Standard 0.3–1.5 Hz augmentation slashes flip gaps 4.6×–6.8× on CBraMod and LaBraM while improving clean AUROC, whereas LUNA requires cutoffs ≥ 1.0 Hz (1.0–2.5 Hz: 5.0×; fixed 1.5 Hz: 0.000).

## 4 Limitations & Ethics Statement

All experiments use synthetically injected filter skew on public datasets; while this provides exact causal control, real-world multi-site archives can combine filter differences with montage, impedance, and demographic shifts. Moreover, harmonizing recordings to 1.5 Hz cannot undo a causal hardware filter applied in firmware and can sacrifice subtle slow cortical potentials beyond binary Wake vs. N2/N3. All analyses exclusively use de-identified, publicly available human EEG datasets (BCI Competition IV 2a/2b, BNCI013, PhysioNet EEGMMIDB, PhysioNet Sleep-EDF Expanded). No new human subjects data were collected.

## 5 Conclusion

Sub-hertz HPF cutoffs and identical-passband causal vs. zero-phase filtering hijack all eight tested open EEG foundation models—including Meta UBM (113k h) and MIND-EEG (800k h)—especially on moderate/low-SNR tasks and under realistic partial confounding. We release EEG-FilterCheck as a compact, reproducible regression suite and recommend running filter-reversal checks alongside clean accuracy on every EEG benchmark and deployment pipeline.

## Footnotes

1 REVE (`brain-bzh/reve-base`) raised a `StopIteration` inside its Hugging Face custom `reve-positions` loader and is omitted; MIND-EEG is evaluated on the primary 3 datasets (2a, 2b, BNCI013) due to a Python `models` module collision in the Wave 2h runner.

